# Breeding bird communities in pine and oak forests in the south of the Central Russian Upland

**DOI:** 10.64898/2026.12.08.772268

**Authors:** Andrey Atemasov, Tatiana Atemasova

## Abstract

The study was conducted in the Homilshanski Lisy and Slobozhanskyi National Parks (Kharkiv region, Ukraine) in 2024. The transect method was used to assess the population density and community structure of breeding birds. Six 5 km transects (three in each park) were designed in pine and oak forests and surveyed twice. A total of 47 bird species were recorded. Total density varied from 729.8 pairs/sq.km in the pine forest to 1350.2 pairs/sq.km in the oak forest. The density in the oak forest was significantly higher than that in the pine forest. The most numerous species in all transects was the Common Chaffinch. In the pine forest, nesting guilds were dominated by ground-nesting birds, while secondary cavity users dominated in the oak forest. Canopy gleaners dominated the community in all transects. The contribution of short-and long-distance migrants to the community was approximately equal in the different forest types.

## Introduction

The Central Russian Upland is located in the central part of Eastern Europe. It stretches from the Oka River in the north to the Siverskyi Donets River in the south. Only a small part of it lies within Ukraine. The Ukrainian part of the Central Russian Upland occupies the southwestern slope of the upland and spans approximately 80,000 square kilometres. It is situated in the forest-steppe and steppe zones. In the Forest-Steppe, forests cover around 10% of the land and are mainly located in river valleys. These are oak forests with an admixture of maple, ash, and linden. On the sandy river terraces, pine forests with oak, birch, alder, and willow predominate (Kubijovyč, 1984).

The avifauna of the Kharkiv region is considered to be sufficiently studied. Several generations of ornithologists have collected a wealth of material. Beginning with the foundational work of N.N. Somov (1897) “Ornithological Fauna of the Kharkov Province”, changes in the bird fauna have been documented (Lisetsky, 1965, 1966; Krivitsky et al., 1983, 1990); the composition of the avifaunas of different forest types and their dependence on various factors were studied (Volchanetsky, 1950, 1952; etc.). Studies of the bird population only began relatively recently. (Lisetsky and Fedorov, 1979; Vergeles, 1991; 1993a, 1993b; Vergeles et al., 1994). They were mainly conducted in forest ecosystems, which are among the least affected by human economic activity. Data were obtained on the nesting population of birds in upland (Vergeles, 1993a; Vergeles et al., 1994; Atemasov et al., 2010, 2011) and floodplain oakeries (Vergeles, 1991; Atemasov, 2005), ravine oak groves (Gudina, 1993; Atemasov et al., 2016), as well as pine forests of different ages (Lisetsky and Fedorov, 1979; Vergeles, 1993a; Stegniy and Pal’val’, 2007; Atemasov and Atemasova, 2024). The wintering bird population was also the subject of study (Vergeles, 1993a; Atemasov and Atemasova, 2025).

The studies provided extensive data on the species composition, abundance, population structure, and organisation of bird communities in various forest habitats. However, analysing the obtained data is complicated by the use of different quantitative bird counting methods. The territory mapping method was used to studying nesting birds in ravine (Gudina, 1993) and floodplain (Atemasov, 2005) oak forests, and the forest-park zone of Kharkiv city (Atemasova, 2015); the transect method was used to studying nesting and wintering birds (Lisetsky and Fedorov, 1979; Vergeles, 1993a; Stegniy and Pal’val’, 2007; etc.); the method of point counts was used to studying nesting birds in upland oak groves and pine forests (Atemasov et al., 2010, 2011; Atemasov and Atemasova, 2024). Numerous comparative studies have shown that each method produces different density estimates. The performance of different methods has been found to depend on different variables, such as habitat structure, season, traits of the bird species under study, study design, and analytical approach (Verner and Ritter, 1985; Hutto et al., 1986; Rempel and Kushneriuk, 2003; Rota et al., 2009). Quantitative comparisons of data obtained using different methods have yielded mixed results (Davies, 1982; Bell and Ferrier, 1985; Loyn, 1986; Chelintsev and Ravkin, 1995; Cherenkov, 1998; Tideman and Pechatnikova, 2002; Cai et al., 2010; Totterman, 2015; Cumming and Henry, 2019; Pascoe et al., 2019).

This study aimed to estimate the density and structure of the breeding bird community in the main forest types (upland oak forests and pine forests) of the southern Central Russian Upland using a single census method.

## Materials and methods

### Study area

The study was conducted in the Homilshanski Lisy and Slobozhanskyi National Parks (Kharkiv region, Ukraine, Figure1) in 2024.

**Figure 1.**
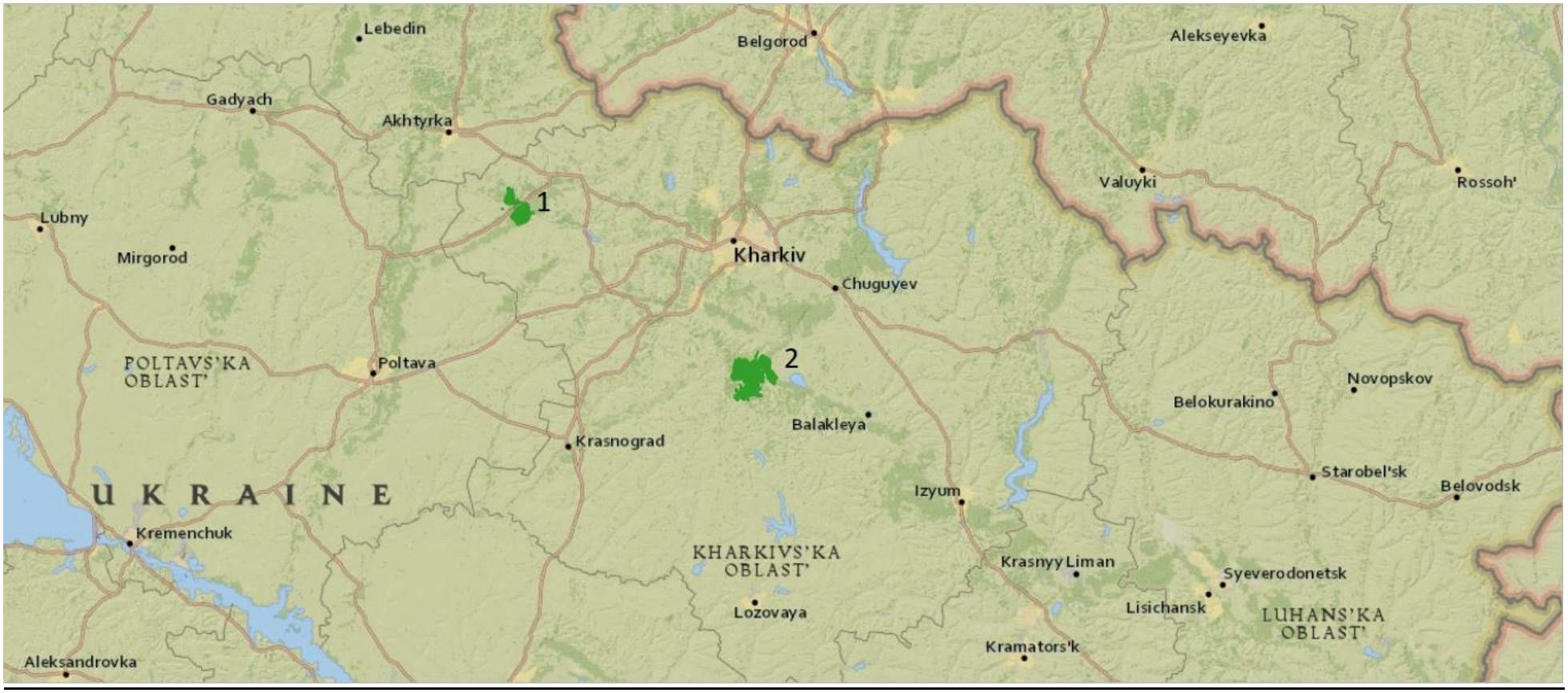
Location of the Slobozhanskyi National Park (1) and Homilshanski lisy National Park (2).

The Homilshanski lisy National Park (HLNP) is located in the northeastern part of Ukraine, in the central part of the Kharkiv region, in the Chuhuiv and Lozova districts, between N 49° 30′ 04ʺ and N 49° 38′ 50ʺ, and E 36° 12′ 40ʺ and E 36° 25′ 30ʺ. Established in in 2005, the park covers an area of 14,314.8 hectares and comprises a large forest on the right bank of the Siverskyi Donets River, its floodplain, and the left-bank sand terrace. Most of the park presents one of the best-preserved old oak massifs on the Left Bank of Ukraine. The Park is also home to pine and oak-pine forests of the sandy terraces, floodplain oak forests, alder, willow and poplar stands, and flood meadows.

The Slobozhanskyi National Park (SNP) is located in the western part of the Kharkiv region, in the Bohodukhiv district, between N 50° 01′ 35ʺ and N 50° 08′ 38ʺ, and E 35° 08′ 11ʺ and E 35° 17′ 52ʺ. The Park was established in 2012 and covers an area of 5,244 hectares. The area in question encompasses the left and the right banks of the Merla River, as well as the confluence of the Merla and Merchik. Forests predominate in the park. Oak forests are common on the right bank of the Merla River, while natural and man-planted pine forests occupy the left bank. Alder and birch swamp forests grow in the depressions of the relief. Most of the park’s forests are of artificial origin (64.3%).

### Methods

The transect line method (strip D.W. Hayne version as modified by Yu.S. Ravkin) was used to assess the population density and community structure of breeding birds (Hayne, 1949; Ravkin, 1967, 1986; Vergeles, 1994). Six 5 km transects (three in each park) were designed. In the SNP, the transects were designed in a pine forest with patches of birch stands (further Pine 1), a pine forest with patches of oak stands (Pine 2), and an oak forest (Oak). In the HLNP, the transects were designed in a pine forest in the economic zone (Pine), in an oak forest in the reserve zone (Oak_res), and in an oak forest in the recreation zone (Oak_recr).

The counts were conducted in the morning (from 6:00 to 9:00). The number of birds encountered was recorded, and the perpendicular distance from the bird (group of birds) to the line of the counting walk was determined at the moment when they first attracted the attention of the enumerator. The distance was determined visually. The nature of the activity of individuals and their behavioural features were separately noted in the record.

When using separate recalculation, all individuals were grouped into the following intervals, depending on the distance of detection: 1) 0 – 12,5 m from the counter; 2) 12,5 – 25 m; 3) 25 – 50 m; 4) 50 – 100 m; 5) 100 – 250 m; 6) over 250 m. The population density was calculated for each species separately by distance intervals. The following formula was used for the calculation:

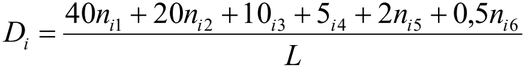

where *D_i_ –* population density of the i-th species, pairs/sq.km,

*n_ij_* – number of individuals of the i-th species encountered in the j-th interval (j=1,2, …, 6),

*L* – transect length, km.

Population density is determined by pairs. A pair is a singing male, two restless adults, an occupied nest and a brood (fledglings are not included in the calculation).

Each transect was surveyed two times (in April and May). The maximum number of breeding pairs for the two counts was assumed to be the real number of breeding pairs.

The breeding avifauna was classified according to nest location (tree cavity, foliage, or ground). Cavity nesters were further divided into species that excavate their nest cavities (cavity excavators) and species that use previously excavated cavities (secondary cavity users). Foliage nesters were further divided into species that nest in trees and species that nest in shrubs. The breeding avifauna was also divided into four classes according to the sites for searching for food (trunk, canopy, shrub, or ground gleaners). Finally, the breeding avifauna was classified into three classes based on migration patterns (long-distance migrants, short-distance migrants, and species that occur year-round in the study area) (Appendix; according to Snow and Perrins, 1998).

A dominant species is defined as one comprising 5% or more of all pairs of all species recorded. Some indices were used to characterise diversity and evenness of the communities: Shannon’s diversity index (H′), Simpson’s diversity index (1-D), Buzas and Gibson’s evenness index (e^H/S^), Berger-Parker index (d, the abundance of the most abundant species, %), Cumulative dominance (the total abundance of the dominant species, %), and Community dominance index (DI, the total abundance of the two most abundant species, %) (Magurran, 2004).

Systematics, nomenclature, and scientific names of bird species follow the IOC World Bird List (v15.1) (Gill et al., 2025).

Community parameters were compared using the Mann-Whitney test. Species composition of different habitats and Parks was compared using a multivariate analysis of variance (PERMANOVA) test. Non-parametric multidimensional scaling was used for the visualisation of the differences between communities. Indicator Value (Dufrene and Legendre, 1997) was calculated for each species. All statistical analyses were performed with R statistical software version 4.4.2 (R Core Team, 2024) and PAST software version 5.2.1 (Hammer et al., 2001).

## Results

A total of 47 bird species were recorded in the pine and oak forests in the SNP and HLNP: 5 cavity excavators, 16 cavity users, 14 tree foliage nesters, 1 shrub foliage nester, and 10 ground nesters. There were 8 trunk-foraging species, 21 canopy-foraging species, 1 shrub-foraging species, and 16 ground-foraging species. In terms of migration, 17 species were long-distance migrants, 8 species were short-distance migrants, and 22 species were residents. Eighteen species were present in all transect (in both habitats and both national parks): Common Wood Pigeon (*Columba palumbus*), Great Spotted Woodpecker (*Dendrocopos major*), Northern Raven (*Corvus corax*), Marsh Tit (*Poecile palustris*), Great Tit (*Parus major*), Long-tailed Tit (*Aegithalos caudatus*), Wood Warbler (*Phylloscopus sibilatrix*), Common Chiffchaff (*Phylloscopus collybita*), Eurasian Nuthatch (*Sitta europaea*)*, Eurasian Treecreeper* (*Certhia familiaris*), Song Thrush (*Turdus philimelos*), Common Blackbird (*Turdus merula*), Spotted Flycatcher (*Muscicapa striata*), European Robin (*Erithacus rubecula*), Collared Flycatcher (*Ficedula albicollis*), Common Chaffinch (*Fringilla coelebs*), Hawfinch (*Coccothraustes coccothraustes*), and European Greenfinch (*Chloris chloris*) (Table 1).

**Table 1.** Results of transect counts of birds in pine and oak forests in the Slobozhanskyi and Homilshanski Lisy National Parks in 2024 (dominant species are indicated in bold, density is given in pairs per sq.km, abundance in %).

| Species | Slobozhanskyi National Park |  |  |  |  |  |
|  | Pine1 |  | Pine2 |  | Oak |  |
|  | density | abundance | density | abundance | density | abundance |
|---|---|---|---|---|---|---|
| *Cuculus canorus* | 0.6 | 0.07 | 0.4 | 0.05 | 5.1 | 0.45 |
| *Columba palumbus* | 3.6 | 0.43 | 10.8 | 1.48 | 12.4 | 1.09 |
| *Streptopelia turtur* | 0 | 0 | 0.4 | 0.05 | 0 | 0 |
| *Scolopax rusticola* | 8 | 0.95 | 0 | 0 | 0 | 0 |
| *Buteo buteo* | 0.1 | 0.01 | 0.4 | 0.05 | 0 | 0 |
| *Upupa epops* | 0.1 | 0.01 | 0 | 0 | 0 | 0 |
| *Jynx torquilla* | 0 | 0 | 0 | 0 | 4.0 | 0.35 |
| *Dendrocoptes medius* | 0 | 0 | 0 | 0 | 21.0 | 1.84 |
| *Dryobates minor* | 1.0 | 0.12 | 0 | 0 | 9.4 | 0.82 |
| *Dendrocopos major* | 5.4 | 0.64 | 23.0 | 3.15 | 19.3 | 1.69 |
| *Dryocopus martius* | 2.1 | 0.25 | 0 | 0 | 4.0 | 0.35 |
| *Picus canus* | 1.0 | 0.12 | 0.4 | 0.05 | 12.0 | 1.05 |
| *Oriolus oriolus* | 1.5 | 0.18 | 1.2 | 0.16 | 0 | 0 |
| *Garrulus glandarius* | 3.0 | 0.36 | 9.0 | 1.23 | 4.0 | 0.35 |
| *Corvus cornix* | 0 | 0 | 0 | 0 | 0 | 0 |
| *Corvus corax* | 0.1 | 0.01 | 0.4 | 0.05 | 0.1 | 0.01 |
| *Periparus ater* | 12.0 | 1.42 | 19.0 | 2.60 | 0 | 0 |
| *Lophophanes cristatus* | 0 | 0 | 0 | 0 | 0 | 0 |
| *Poecile palustris* | 15.0 | 1.78 | 23.4 | 3.21 | 10.0 | 0.88 |
| *Poecile montanus* | 8.0 | 0.95 | 5.4 | 0.74 | 0 | 0 |
| *Cyanistes caeruleus* | 8.0 | 0.95 | 10.0 | 1.37 | 39.0 | 3.42 |
| *Parus major* | **92.2** | **10.94** | **59.4** | **8.14** | **111.2** | **9.75** |
| *Lullula arborea* | 9.0 | 1.07 | 0 | 0 | 0 | 0 |
| *Aegithalos caudatus* | 3.0 | 0.36 | 8.0 | 1.10 | 2.0 | 0.18 |
| *Phylloscopus sibilatrix* | **122.6** | **14.55** | **101.2** | **13.87** | 20.0 | 1.75 |
| *Phylloscopus trochilus* | 4.4 | 0.52 | 0 | 0 | 1.0 | 0.09 |
| *Phylloscopus collybita* | **113.2** | **13.44** | **71.4** | **9.78** | 28.4 | 2.49 |
| *Sylvia atricapilla* | 0 | 0 | 22.4 | 3.07 | 17.0 | 1.49 |
| *Regulus regulus* | 8.0 | 0.95 | 0 | 0 | 0 | 0 |
| *Troglodytes troglodytes* | 0 | 0 | 0 | 0 | 4.0 | 0.35 |
| *Sitta europaea* | 2.0 | 0.24 | 14.4 | 1.97 | 36.2 | 3.17 |
| *Certhia familiaris* | 9.0 | 1.07 | 2.0 | 0.27 | 20.0 | 1.75 |
| *Turdus philomelos* | 13.2 | 1.57 | 19.8 | 2.71 | 19.0 | 1.67 |
| *Turdus merula* | 1.4 | 0.17 | 10.4 | 1.43 | 29.5 | 2.59 |
| *Muscicapa striata* | **44.0** | **5.22** | 8.0 | 1.10 | 12.0 | 1.05 |
| *Erithacus rubecula* | **99.4** | **11.80** | **115.4** | **15.81** | **105.0** | **9.21** |
| *Luscinia luscinia* | 0 | 0 | 0 | 0 | 0 | 0 |
| *Ficedula parva* | 0 | 0 | 12.0 | 1.64 | 14.0 | 1.23 |
| *Ficedula hypoleuca* | 0 | 0 | 0 | 0 | 0 | 0 |
| *Ficedula albicollis* | 26.0 | 3.09 | 30.0 | 4.11 | **291.0** | **25.51** |
| *Phoenicurus phoenicurus* | 28.0 | 3.32 | 0 | 0 | 0 | 0 |
| *Anthus trivialis* | 19.2 | 2.28 | 5.0 | 0.69 | 0 | 0 |
| *Fringilla coelebs* | **159.4** | **18.92** | **140.6** | **19.27** | **248.0** | **21.74** |
| *Coccothraustes coccothraustes* | 12.0 | 1.42 | 2.0 | 0.27 | 26.0 | 2.28 |
| *Chloris chloris* | 3.0 | 0.36 | 4.0 | 0.55 | 8.0 | 0.70 |
| *Carduelis carduelis* | 4.0 | 0.47 | 0 | 0 | 8.0 | 0.70 |
| *Emberiza citrinella* | 0 | 0 | 0 | 0 | 0 | 0 |
| Species | Homilshanski Lisy National Park |  |  |  |  |  |
|  | Oak_zap |  | Oak_recr |  | Pine |  |
|  | density | abundance | density | abundance | density | abundance |
| *Cuculus canorus* | 0 | 0 | 0.2 | 0.02 | 0.1 | 0.01 |
| *Columba palumbus* | 0.8 | 0.06 | 0.4 | 0.03 | 0.1 | 0.01 |
| *Streptopelia turtur* | 0 | 0 | 0 | 0 | 0 | 0 |
| *Scolopax rusticola* | 0 | 0 | 0 | 0 | 0 | 0 |
| *Buteo buteo* | 0 | 0 | 0 | 0 | 0 | 0 |
| *Upupa epops* | 0 | 0 | 0.1 | 0.01 | 8.0 | 0.78 |
| *Jynx torquilla* | 0 | 0 | 1.0 | 0.08 | 0 | 0 |
| *Dendrocoptes medius* | 0.4 | 0.03 | 0 | 0 | 0 | 0 |
| *Dryobates minor* | 2.8 | 0.21 | 4.4 | 0.35 | 0 | 0 |
| *Dendrocopos major* | 17.0 | 1.26 | 27.0 | 2.18 | 8.4 | 0.82 |
| *Dryocopus martius* | 1.0 | 0.07 | 1.1 | 0.09 | 0 | 0 |
| *Picus canus* | 0.4 | 0.03 | 0.1 | 0.01 | 0 | 0 |
| *Oriolus oriolus* | 0.4 | 0.03 | 1.0 | 0.08 | 1.0 | 0.10 |
| *Garrulus glandarius* | 0 | 0 | 0 | 0 | 0 | 0 |
| *Corvus cornix* | 0 | 0 | 1.0 | 0.08 | 0.4 | 0.04 |
| *Corvus corax* | 0.5 | 0.04 | 0.1 | 0.01 | 0.1 | 0.01 |
| *Periparus ater* | 0 | 0 | 0 | 0 | 0 | 0 |
| *Lophophanes cristatus* | 0 | 0 | 0 | 0 | 8.0 | 0.78 |
| *Poecile palustris* | 12.0 | 0.89 | 8.0 | 0.65 | 20.0 | 1.95 |
| *Poecile montanus* | 0 | 0 | 0 | 0 | 8.0 | 0.78 |
| *Cyanistes caeruleus* | 47.0 | 3.48 | 25.0 | 2.02 | 0 | 0 |
| *Parus major* | **102.4** | **7.58** | **113.6** | **9.16** | **101.8** | **9.93** |
| *Lullula arborea* | 0 | 0 | 0 | 0 | 0 | 0 |
| *Aegithalos caudatus* | 6.0 | 0.44 | 4.0 | 0.32 | 4.0 | 0.39 |
| *Phylloscopus sibilatrix* | **91.8** | **6.80** | **118.0** | **9.52** | **129.8** | **12.66** |
| *Phylloscopus trochilus* | 0 | 0 | 0 | 0 | 0 | 0 |
| *Phylloscopus collybita* | 6.4 | 0.47 | 14.0 | 1.13 | **125.3** | **12.23** |
| *Sylvia atricapilla* | 23.0 | 1.70 | 19.0 | 1.53 | 20.0 | 1.95 |
| *Regulus regulus* | 0 | 0 | 0 | 0 | 0 | 0 |
| *Troglodytes troglodytes* | 0 | 0 | 0 | 0 | 0 | 0 |
| *Sitta europaea* | 24.2 | 1.79 | 51.8 | 4.18 | 6.0 | 0.59 |
| *Certhia familiaris* | 15.4 | 1.14 | 11.0 | 0.89 | 23.4 | 2.28 |
| *Turdus philomelos* | 22.8 | 1.69 | 13.4 | 1.08 | 14.7 | 1.43 |
| *Turdus merula* | 3.6 | 0.27 | 7.5 | 0.61 | 4.0 | 0.39 |
| *Muscicapa striata* | **68.0** | **5.04** | 38.0 | 3.07 | 38.0 | 3.71 |
| *Erithacus rubecula* | **171.0** | **12.66** | **132.0** | **10.65** | 75.0 | 7.32 |
| *Luscinia luscinia* | 0 | 0 | 0.4 | 0.03 | 1.0 | 0.10 |
| *Ficedula parva* | 23.0 | 1.70 | 28.4 | 2.29 | 4.0 | 0.39 |
| *Ficedula hypoleuca* | 4.0 | 0.30 | 0 | 0 | 2.0 | 0.20 |
| *Ficedula albicollis* | **235.0** | **17.40** | **238.0** | **19.20** | 40.0 | 3.90 |
| *Phoenicurus phoenicurus* | 0 | 0 | 0 | 0 | 34.0 | 3.32 |
| *Anthus trivialis* | 12.0 | 0.89 | 0 | 0 | 43.4 | 4.23 |
| *Fringilla coelebs* | **414.9** | **30.73** | **359.0** | **28.96** | **289.4** | **28.24** |
| *Coccothraustes coccothraustes* | 32.0 | 2.37 | 16.0 | 1.29 | 12.0 | 1.17 |
| *Chloris chloris* | 10.4 | 0.77 | 4.0 | 0.32 | 3.0 | 0.29 |
| *Carduelis carduelis* | 0 | 0 | 2.0 | 0.16 | 0 | 0 |
| *Emberiza citrinella* | 2.0 | 0.15 | 0 | 0 | 0 | 0 |

The total number of species on the transect varied from 29 to 36; total density varied from 729.8 pairs/sq.km in transect Pine 2 in SNP to 1350.2 pairs/sq.km in the oak forest in the reserve zone of the HLNP (Table 2). The density in the oak forest is significantly higher than the density in the pine forest (Mann-Whitney U test, Z=-1.96, p<0.05). The number of dominant species on each transect ranged from 4 to 6. Berger-Parker index ranged from 18.9% to 30.7%; the value in HLNP was significantly higher than in SNP (Mann-Whitney U test, Z= -1.96, p<0.05). Community Dominance Index (DI) ranged from 33.5% to 48.8%; DI in the oak forest was significantly higher than DI in the pine forest (Mann-Whitney U test, Z= -1.96, p<0.05). Cumulative dominance ranged from 66.2% to 80.2 % and did not differ significantly between habitats and parks. The total list of dominant species includes seven species: Common Chaffinch (up to 30.7%), Collared Flycatcher (up to 25.5%), European Robin (up to 15.8%), Wood Warbler (up to 14.6%), Common Chiffchaff (up to 13.4%), Great Tit (up to 10.9%), Spotted Flycatcher (up to 5.2%). The most numerous species in all transects is the Common Chaffinch. Common Chaffinch and Great Tit are dominant on all transects. Two species, Wood Warbler and European Robin, are dominant on 5 out of 6 transects. Two other species, Common Chiffchaff and Collared Flycatcher, are dominant on 3 out of 6 transects. Spotted Flycatcher was recorded as dominant only on one transect. Among dominant species, the density of Great Tit and Collared Flycatcher is significantly higher in oak forests, while the density of Common Chiffchaff is significantly higher in pine forests (Table 3). A comparison of the parks reveals a significantly higher density of Common Chaffinch in HLNP than in SNP.

**Table 2.** Parameters of the breeding bird communities in pine and oak forests in Slobozhanskyi and Homilshanski lisy National Parks in 2024.

| Parameter | Slobozhanskyi National Park |  |  |
|  | Pine1 | Pine2 | Oak |
|---|---|---|---|
| Number of species and pairs |  |  |  |
| Number of species | 36 | 30 | 31 |
| Number of pairs (pairs/sq.km) | 842.5 | 729.8 | 1140.6 |
| Dominance |  |  |  |
| Number of dominant species | 6 | 5 | 4 |
| Berger-Parker index (%) | 18.9 | 19.3 | 21.7 |
| Cumulative dominance (%) | 74.9 | 66.9 | 66.2 |
| Community dominance (DI, %) | 33.5 | 35.1 | 47.3 |
| Indices |  |  |  |
| Shannon's diversity index (H') | 2.617 | 2.627 | 2.524 |
| Simpson's diversity index (1-D) | 0.8931 | 0.8958 | 0.8639 |
| Buzas and Gibson's evenness index (e<sup>H/S</sup>) | 0.3805 | 0.4610 | 0.4026 |
| Parameter | Homilshanski Lisy National Park |  |  |
|  | Oak_res | Oak_recr | Pine |
| Number of species and pairs |  |  |  |
| Number of species | 29 | 31 | 30 |
| Number of pairs (pairs/sq.km) | 1350.2 | 1239.5 | 1024.9 |
| Dominance |  |  |  |
| Number of dominant species | 6 | 5 | 5 |
| Berger-Parker index (%) | 30.7 | 29.0 | 28.2 |
| Cumulative dominance (%) | 80.2 | 77.5 | 70.4 |
| Community dominance (DI, %) | 48.1 | 48.2 | 40.9 |
| Indices |  |  |  |
| Shannon's diversity index (H') | 2.306 | 2.282 | 2.456 |
| Simpson's diversity index (1-D) | 0.8434 | 0.8462 | 0.8671 |
| Buzas and Gibson's evenness index (e<sup>H/S</sup>) | 0.3459 | 0.3161 | 0.3885 |

**Table 3.**
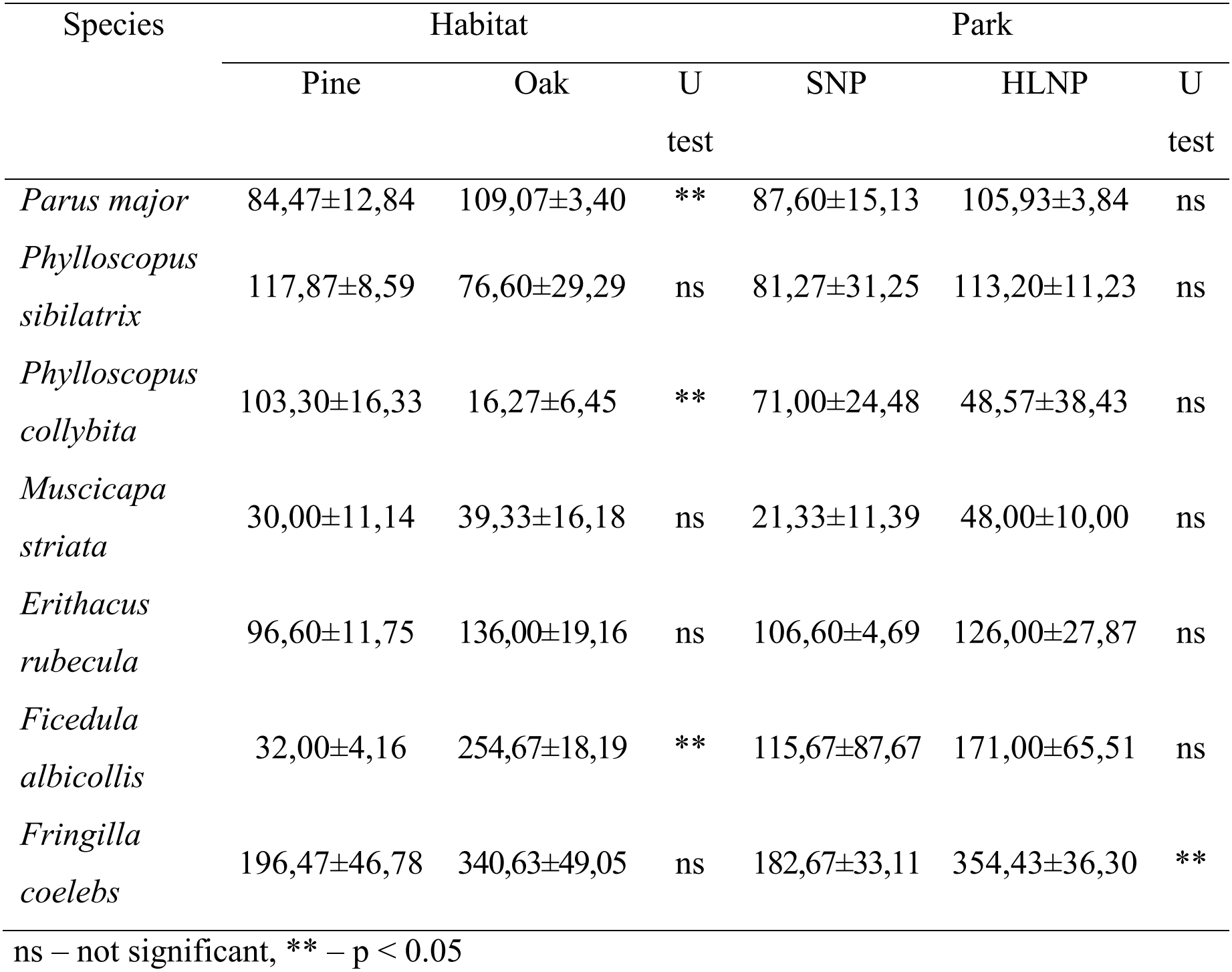
Average density of dominant species in different habitats of the studied parks (pairs/sq.km).

| Species | Habitat |  |  | Park |  |  |
|  | Pine | Oak | U test | SNP | HLNP | U test |
|---|---|---|---|---|---|---|
| *Parus major* | 84,47±12,84 | 109,07±3,40 | ** | 87,60±15,13 | 105,93±3,84 | ns |
| *Phylloscopus sibilatrix* | 117,87±8,59 | 76,60±29,29 | ns | 81,27±31,25 | 113,20±11,23 | ns |
| *Phylloscopus collybita* | 103,30±16,33 | 16,27±6,45 | ** | 71,00±24,48 | 48,57±38,43 | ns |
| *Muscicapa striata* | 30,00±11,14 | 39,33±16,18 | ns | 21,33±11,39 | 48,00±10,00 | ns |
| *Erithacus rubecula* | 96,60±11,75 | 136,00±19,16 | ns | 106,60±4,69 | 126,00±27,87 | ns |
| *Ficedula albicollis* | 32,00±4,16 | 254,67±18,19 | ** | 115,67±87,67 | 171,00±65,51 | ns |
| *Fringilla coelebs* | 196,47±46,78 | 340,63±49,05 | ns | 182,67±33,11 | 354,43±36,30 | ** |

ns – not significant, \*\* – p < 0.05

Shannon’s diversity index ranged from 2.28 to 2.63. The value of H’ in SNP is significantly higher than in HLNP (Mann-Whitney U test, Z= -1.96, p<0.05), and does not differ significantly between habitats. The Simpson’s diversity index ranged from 0.843 to 0.896. Value of 1-D in pine forests is significantly higher than in oak forests (Mann-Whitney U test, Z= -1.96, p<0.05), and does not differ significantly between parks. The Buzas and Gibson’s evenness index ranged from 0.316 to 0.461. The value of e^H/S^ does not differ significantly between habitats and parks (Table 2).

Nesting guilds in the pine forest were dominated (from 37.8 to 44.6%) by birds nesting on the ground, while secondary cavity users dominated in the oak forest (from 39.8 to 48.0%, Figure 2A). Canopy gleaners dominated the community in all transects (from 68.0 to 78.2%, Figure 2B). The contribution of short-distance and long-distance migrants to the community is approximately the same in different forest types; in pine forests there are slightly more long-distance migrants, and in oak forests there are more short-distance migrants. Resident species are the smallest group (from 17.9 to 27.0%, Figure 2C).

**Figure 2.**
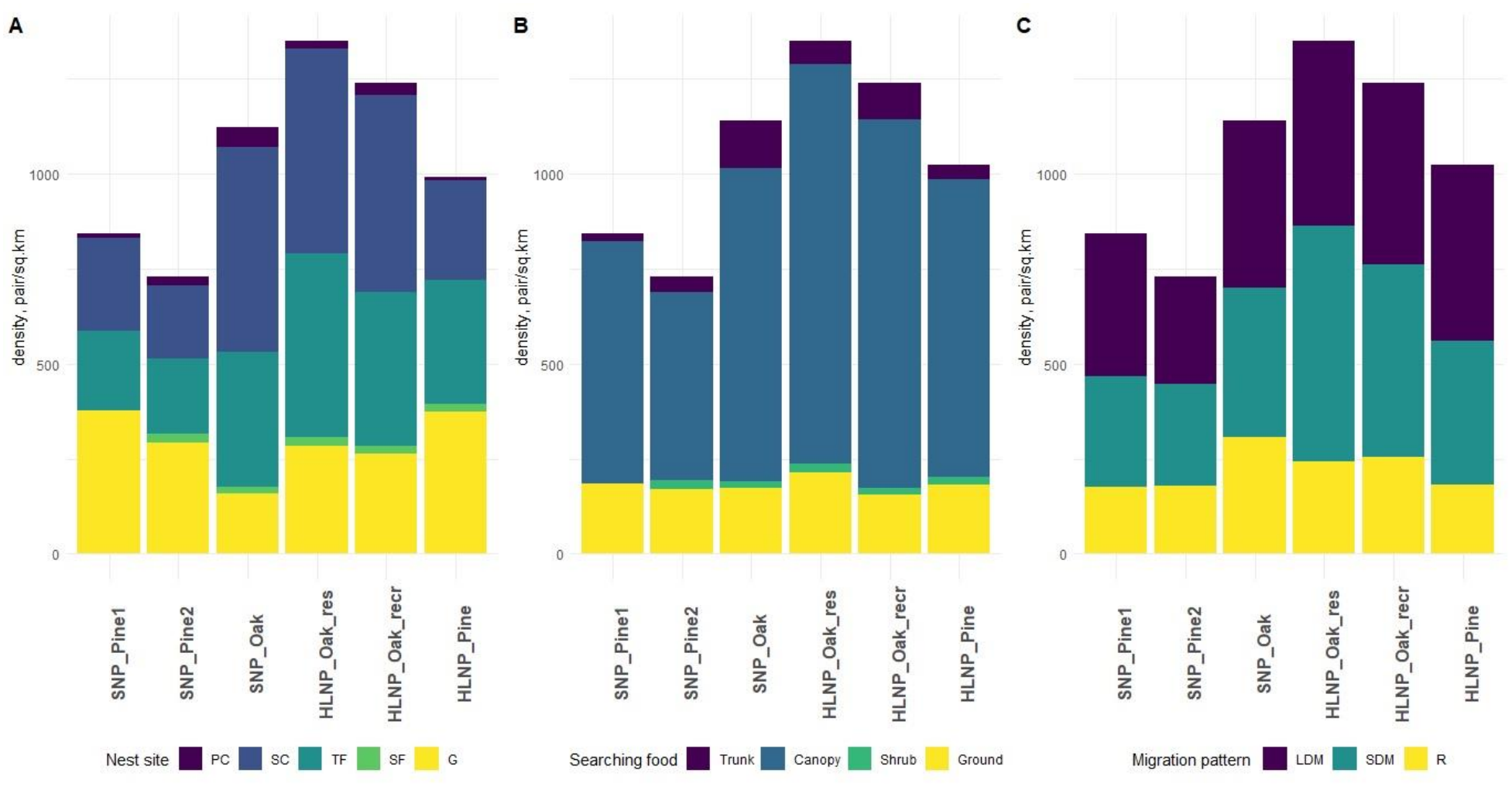
Structure of breeding bird communities in the oak and pine forests in oak and pine forests in Slobozhanskyi and Homilshanski Lisy National Parks: A) by nest location, B) by forage searching, C) by migratory pattern (for abbreviations, see Appendix).

The PERMANOVA showed that bird community composition depended primarily on habitat (type of forest, pine or oak); the components of variation explained 72.5% of the total variation (Table 4, Figure 3). None of the 47 bird species showed a significant Indicator Value (IndVal). 20 species are associated with pine forest, and 27 species are associated with oak forest. Table 4 includes the species for which the IndVal is higher than 0.5.

**Figure 3.**
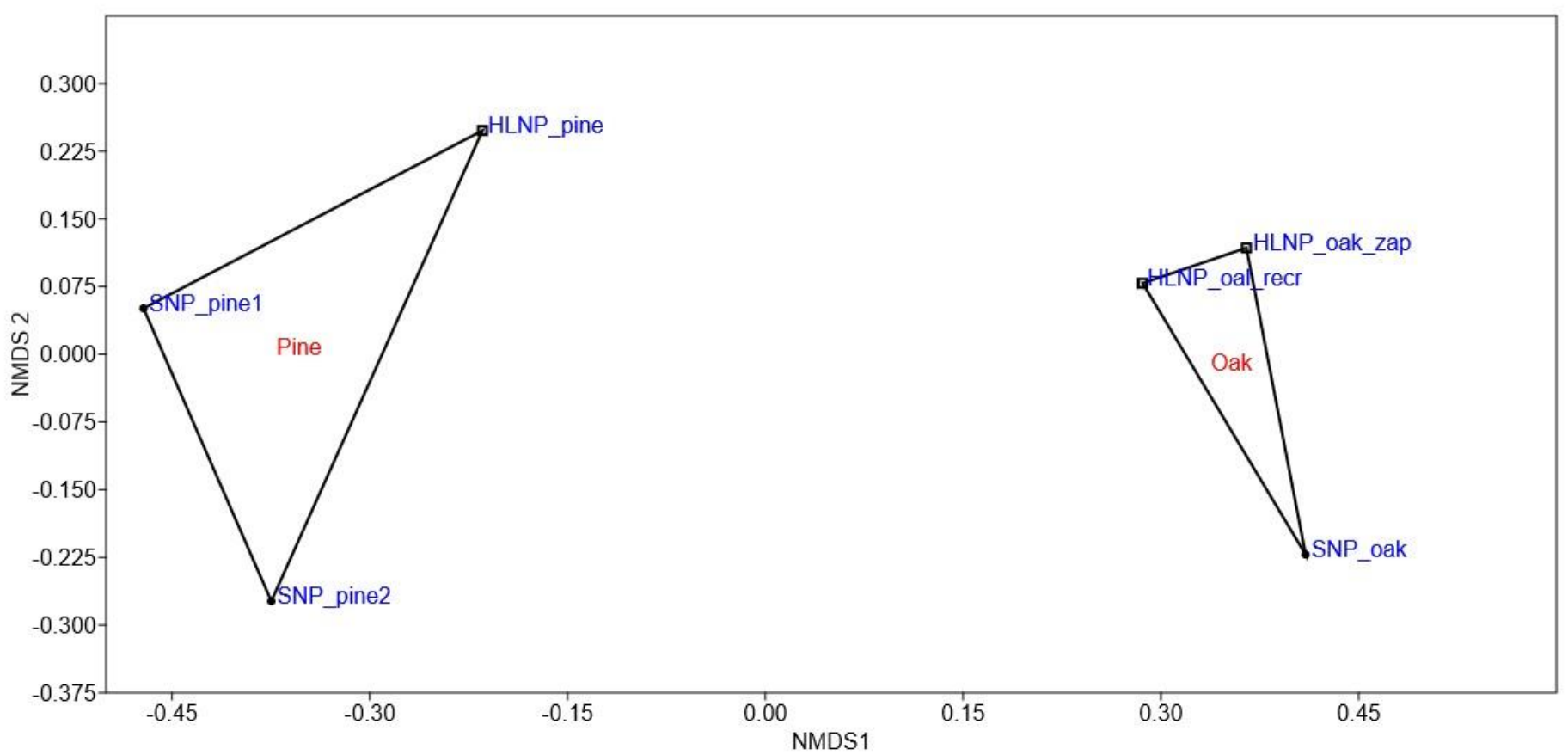
Non-metric multidimensional scaling (NMDS) ordination plot visualising dissimilarity between bird communities in pine and oak forests in the Homilshanski Lisy and Slobozhanskyi National Parks based on Bray-Curtis dissimilarity.

**Table 4.** Two-way PERMANOVA outputs for bird community structure (Euclidean distance matrices) in oak and pine forests in Slobozhanskyi and Homilshanski Lisy National Parks.

| Source | Sum of sqrs | df | Mean square | F | R<sup>2</sup> | p |
|---|---|---|---|---|---|---|
| Habitat | 128486 | 1 | 128486 | 31.158 | 0.725 | 0.011** |
| Park | 32769 | 1 | 32769 | 7.946 | 0.185 | 0.067 |
| Interaction | 7702 | 1 | 7702 | 1.868 | 0.043 | 1 |
| Residual | 8247 | 2 | 4124 |  | 0.047 |  |
| Total | 177204 | 5 |  |  | 1.000 |  |

\*\* – p < 0.05

**Table 5.** Indicator bird species in the oak and pine forests in the Homilshanski Lisy and Slobozhanskyi National Parks.

| Species | Habitat | IndVal | p |
|---|---|---|---|
| *Poecile montanus* | Pine | 0.972 | 0.114 |
| *Phylloscopus collybita* | Pine | 0.927 | 0.114 |
| *Poecile palustris* | Pine | 0.869 | 0.114 |
| *Oriolus oriolus* | Pine | 0.763 | 0.209 |
| *Phoenicurus phoenicurus* | Pine | 0.702 | 0.416 |
| *Periparus ater* | Pine | 0.682 | 0.412 |
| *Anthus trivialis* | Pine | 0.614 | 0.211 |
| *Buteo buteo* | Pine | 0.570 | 0.412 |
| *Phylloscopus sibilatrix* | Pine | 0.560 | 0.212 |
| *Ficedula albicollis* | Oak | 0.986 | 0.114 |
| *Cyanistes caeruleus* | Oak | 0.909 | 0.114 |
| *Sitta europaea* | Oak | 0.862 | 0.114 |
| *Ficedula parva* | Oak | 0.832 | 0.114 |
| *Coccothraustes coccothraustes* | Oak | 0.813 | 0.114 |
| *Dryobates minor* | Oak | 0.790 | 0.114 |
| *Chloris chloris* | Oak | 0.737 | 0.212 |
| *Fringilla coelebs* | Oak | 0.729 | 0.211 |
| *Parus major* | Oak | 0.680 | 0.114 |
| *Erithacus rubecula* | Oak | 0.659 | 0.221 |
| *Dendrocopos major* | Oak | 0.579 | 0.318 |
| *Jynx torquilla* | Oak | 0.570 | 0.403 |

## Discussion and conclusions

Our research was conducted in the western and central parts of the Kharkiv region, which belong to the forest-steppe zone, where most of the forests are located. Forests of natural and artificial origin occupy 10.4% of the territory of the Kharkiv region. Zonal types of forest vegetation are upland broad–leaved mixed forests (upland oak grove). In addition to zonal types of forest vegetation, pine and oak-pine forests and floodplain forests are widespread. Anthropogenic impact on forest vegetation consists of thinning in forest areas, planting of pine monocultures in place of pine and oak-pine forests, and significant recreational impact around cities and large settlements. This leads to thinning of undergrowth, suppression of processes of renewal of native species, and destruction of moss-lichen cover (Gorelova and Alyokhin, 2002).

Previous studies have shown that in the south of the Central Russian Upland, nesting bird communities in pine forests are poorer and less numerous than those in broad-leaved forests (Atemasova, 2010). Thus, quantitative surveys conducted in the late 1980s and early 1990s showed that oak forests are home to 50 bird species (total density 1530±178 pairs/sq.km), young pine forests – 15-20 species (1000-1200 pairs/sq.km), and middle-aged pine forests – 42 species (1506±100 pairs/sq.km) (Vergeles, 1993a). The results of our research also show that the overall density of nesting birds in oak forests is higher than in pine forests (1140–1350 pairs/sq.km and 730–1025 pairs/sq.km, respectively). However, the indices of biological diversity are higher in pine forests. Thus, the Shannon index values in oak forests are 2.28–2.52, while in pine forests, they are 2.46‒2.63 (Table 2). This picture is due to the high degree of dominance of two species – the Common Chaffinch and the Collared Flycatcher (Table 1). Thus, the number of Common Chaffinches in oak forests is 248-415 pairs/sq.km (from 21.7 to 30.7% of the total number), while in pine forests, it comprises140-289 pairs/sq.km (from 18.9 to 28.2%). The number of Collared Flycatchers in oak forests is 235-291 pairs/sq.km (17.4-25.5%) and 26.0-40.0 pairs/sq.km (3.1-4.1%), respectively.

The Common Chaffinch is the most numerous bird species of the East European Plain (Ravkin and Ravkin, 2005). Its numbers significantly exceed not only the numbers of all bird species of the forest zone of Europe, but also those of all European bird species in general (Payevsky, 2020). The dominant position of the Common Chaffinch is due to some biological properties that are absent or less pronounced in other passerine birds. These include a very wide range of consumed plant and animal food, very diverse places and methods of obtaining it, characterising the Common Chaffinch as a non-specialised gatherer (Vengerov, 2022). The Common Chaffinch avoids the middle part of dense coniferous forests, gravitating towards forest edges and deciduous, sparse forests. Mixed and broad-leaved forests of the forest and forest-steppe zone are the optimal habitat for this species. In the territory of the East European Plain, the nesting density of the Common Chaffinch is higher in mixed and deciduous forests than in pine stands (Ravkin and Ravkin 2005). A dependence of the occurrence of the species on the presence of oak in the forest stand has also been established (Puzachenko, 1986; Podolsky, 1989).

The Collared Flycatcher inhabits various types of deciduous, less often mixed and coniferous forests. It prefers the oldest, sparse areas of deciduous forest with a large number of hollow trees, forests of river floodplains, forest edges, clearings, and forest roads (Peklo, 1987). In pine forests, it settles in the presence of hollow trees, artificial nests, or oak and birch patches (Atemasov and Atemasova, 2024).

If we exclude data on the number of Common Chaffinch and Collared Flycatcher from the calculations, the total nesting density of the remaining species in oak and pine forests is approximately the same; there are no reliable differences in the values of diversity indices and the composition of communities between oak and pine forests.

The main reasons why the diversity of nesting birds in pine forests turned out to be higher than in oak groves may be the greater mosaic nature of the vegetation cover in pine forests and the protected status.

Due to the presence of different conditions, mosaic habitats can support a greater number of species than homogeneous areas. The mosaic alternation of forest stands of different age classes and tree species creates better living conditions for forest birds. The amount, composition and configuration of the forest usually have positive effects on birds (Cours and Duflot, 2025). Pine forests of the national parks of the Kharkiv region include areas of different ages, and in the Slobozhanskyi National Park, there are also patches of deciduous (birch, alder and oak) forests. As shown by the results of the previous studies (Atemasov and Atemasova, 2024), the species richness and density of birds in deciduous patches are higher than in the surrounding pine stands. Oak forests are more homogeneous in their composition and are represented mainly by middle-aged stands of coppice origin. In oak forests, there are patches of overgrown clearings, but the species richness and density of birds in them are low (Atemasov and Atemasova, 2019).

Changes in the structure, composition and dynamics of managed forests lead to changes in the biodiversity of forest species. Some taxa are more susceptible to the influence of forestry than others. The response of birds is heterogeneous and depends on landscape features (Paillet et al., 2010). We conducted studies in the territory of national parks where economic activity has not been carried out for 20 years (in the Homilshanski Lisy National Park) and 13 years (in the Slobozhanskyi National Park). Comparison of our data with the results obtained in managed forests (Lisetsky and Fedorov, 1979; Vergeles, 1993a; Stegniy and Pal’val’, 2007) indicate a negative impact of human activity on forest birds. Clear-cutting, felling of old trees, damage to the shrub and herbaceous layer, and disturbance factors during forestry work lead to the impoverishment of the avifauna.

---

**Appendix.** Bird species recorded during counts, grouped into guilds based on their nesting and foraging sites, and migration patterns.

| Bird species | Bird guilds according to the nest sites<sup>*)</sup> | Bird guilds according to the searching food<sup>**)</sup> | Bird guilds according to the migration pattern<sup>***)</sup> |
|---|---|---|---|
| *Cuculus canorus* | - <sup>*****)</sup> | Canopy | LDM |
| *Columba palumbus* | TF | Ground | SDM |
| *Streptopelia turtur* | TF | Ground | SDM |
| *Scolopax rusticola* | G | Ground | SDM |
| *Buteo buteo* | TF | - <sup>****)</sup> | LDM |
| *Upupa epops* | SC | Ground | LDM |
| *Jynx torquilla* | SC | Trunk | LDM |
| *Dendrocoptes medius* | PC | Trunk | R |
| *Dryobates minor* | PC | Trunk | R |
| *Dendrocopos major* | PC | Trunk | R |
| *Dryocopus martius* | PC | Trunk | R |
| *Picus canus* | PC | Trunk | R |
| *Oriolus oriolus* | TF | Canopy | LDM |
| *Garrulus glandarius* | TF | Ground | R |
| *Corvus cornix* | TF | Ground | R |
| *Corvus corax* | TF | Ground | R |
| *Periparus ater* | SC | Canopy | R |
| *Lophophanes cristatus* | SC | Canopy | R |
| *Poecile palustris* | SC | Canopy | R |
| *Poecile montanus* | SC | Canopy | R |
| *Cyanistes caeruleus* | SC | Canopy | R |
| *Parus major* | SC | Canopy | R |
| *Lullula arborea* | G | Ground | SDM |
| *Aegithalos caudatus* | SC | Canopy | R |
| *Phylloscopus sibilatrix* | G | Canopy | LDM |
| *Phylloscopus trochilus* | G | Canopy | LDM |
| *Phylloscopus collybita* | G | Canopy | LDM |
| *Sylvia atricapilla* | SF | Shrub | LDM |
| *Regulus regulus* | TF | Trunk | R |
| *Troglodytes troglodytes* | G | Ground | R |
| *Sitta europea* | SC | Trunk | R |
| *Certhia familiaris* | SC | Trunk | R |
| *Turdus philimelos* | TF | Ground | LDM |
| *Turdus merula* | TF | Ground | SDM |
| *Muscicapa striata* | SC | Canopy | LDM |
| *Erithacus rubecula* | G | Ground | SDM |
| *Luscinia luscinia* | G | Ground | LDM |
| *Ficedula parva* | SC | Canopy | LDM |
| *Ficedula hypoleuca* | SC | Canopy | SDM |
| *Ficedula albicollis* | SC | Canopy | LDM |
| *Phoenicurus phoenicurus* | SC | Ground | LDM |
| *Anthus trivialis* | G | Ground | LDM |
| *Fringilla coelebs* | TF | Canopy | SDM |
| *C. coccothraustes* | TF | Canopy | SDM |
| *Carduelis carduelis* | TF | Canopy | R |
| *Emberiza citrinella* | G | Ground | R |

<sup>\*)</sup> Nest location: PC – primary cavity user (cavity excavator), SC – secondary cavity user, TF – tree foliage nester, SH – shrub foliage nester, G – ground nester.
<sup>\*\*)</sup> Forage searching: Trunk – trunk gleaner, Canopy – canopy gleaner, Shrub – shrub gleaner, Ground – ground gleaner.
<sup>\*\*\*)</sup> Migratory pattern: LDM – long-distance migrant, SDM – short-distance migrant, R – resident.
<sup>\*\*\*\*)</sup> Bird of prey.
<sup>\*\*\*\*\*)</sup> Nest parasite.
<sup>\*\*\*\*\*\*)</sup> Gets food on the flight.

## Notes

### Competing Interest Statement

The authors have declared no competing interest.

